# Immunogenicity-aware profiling and redesign of de novo protein binders

**DOI:** 10.64898/2026.11.30.770255

**Authors:** Bingsong Zeng, Peiyang Tang, Doeun Kim, Jae Won Choi, Xixiao Pan, Jin Hao Hong, Longwei Liu, Ruishan Liu

## Abstract

Generative protein design workflows have transformed binder discovery, yet immunogenicity of designed binders is rarely treated as a design objective. HLA presentation, self-similarity, and population coverage have never been simultaneously addressed for these binders. Here, we present a population-aware framework that quantifies and reduces predicted HLA class I immunogenicity in de novo binders. The framework integrates population-specific HLA presentation prediction, self-tolerance adjustment, and deimmunization of high-risk peptide hotspots. Across 345 binders from three generative workflows against 23 targets, predicted immunogenicity varies more between design models than between reference populations. RFdiffusion/ProteinMPNN binders carry the most self-similar peptides and are the most immunogenic, largely through motifs matching A*02:01, whose P2 and P9 anchors lie on the same hydrophobic face of an amphipathic α-helix, linking a motif favored by generative design to immunogenicity risk. One to three targeted substitutions in highly immunogenic PD-L1 binders reduce predicted immunogenicity scores by 39.6% for a binding-energy penalty of 1.03 kcal/mol. In human PBMC co-culture, a deimmunized PD-L1 binder reduced T-cell activation by 3.2 folds relative to its wild-type while preserving binding-dependent cytotoxic activity. HLA-I immunogenicity is therefore an actionable design objective for generative protein engineering.

## Introduction

Protein binders that recognize specific molecular targets are powerful tools for perturbing biological pathways,^1,2^ blocking or modulating protein interactions,^3,4^ detecting biomarkers,^5,6^ and developing therapeutic or diagnostic reagents.^5,7^ Traditional approaches to binder discovery, including immunization,^8,9^ display,^10,11^ or synthetic library screening,^12–14^ have been successful but usually time- and resource-consuming. Computational de novo design offers an efficient, complementary route in which target surface, binder architecture, size, and stability can be specified from the beginning.^15–22^ This has made designed binders increasingly important for targets that may be difficult to access with conventional discovery workflows. Recent advances in generative artificial intelligence (AI) models have accelerated the transition from artificially engineered protein design to scalable target-conditioned binder generation.^23,24^ RFdiffusion, for example, enables the generation of target-conditioned protein backbones and has demonstrated experimental de novo binder design across diverse protein targets.^21^ Newer models such as BoltzGen,^25^ Proteina Complexa,^26^ and BindCraft^27^ further extend the scale, range of targets, and automation of such computational approach. These advances make it increasingly feasible to generate large candidate libraries in silico before experimental screening.

For de novo binders intended for clinical translation, however, structural accuracy and target engagement alone are insufficient for ensuring therapeutic suitability. Even functionally optimized binders may contain peptides that are readily processed and presented by human leukocyte antigen (HLA) molecules and subsequently recognized as foreign by T-cells.^28,29^ The resulting immune responses may promote anti-drug antibody formation, alter pharmacokinetics, compromise therapeutic efficacy, and elicit clinically significant adverse reactions.^30–34^ These considerations highlight immune compatibility as an essential dimension of therapeutic protein engineering.

Computational removal of potential HLA epitopes have long been used to reduce the immunogenicity of protein therapeutics, with previous work framing deimmunization as a multiobjective optimization problem balancing predicted immune recognition against molecular function.^35–39^ Although HLA presentation is a critical step in adaptive immune recognition,^40,41^ peptide presentation does not necessarily translate into immune recognition, particularly for peptides shared with endogenous human proteins that may be subject to self-tolerance. Accounting for self-tolerance is therefore particularly relevant to de novo binders, whose sequences are selected primarily for target binding instead of similarity to human proteins tolerated by T-cells.^18,21,22^ Furthermore, HLA alleles exhibit diverse peptide-binding specificities, and their frequencies vary across human populations,42–44 introducing a population-dependent dimension to immunogenicity. Integrating HLA presentation, human self-tolerance, and population-level HLA diversity could therefore provide a more comprehensive foundation for systematic immunogenicity profiling and targeted sequence redesign of de novo protein binders.

Here, we introduce an immune-aware binder redesign framework that integrates HLA class I (HLA-I) presentation predictions, human-proteome similarity as a proxy for self-tolerance, and population-specific HLA frequencies to quantify and mitigate predicted immunogenicity in de novo protein binders. The framework generates peptide-, allele-, and population-level immunogenicity profiles, identifying sequence hotspots and HLA-I alleles that contribute disproportionately to predicted immunogenicity, and uses these hotspots to guide targeted sequence redesign while largely preserving binder functionality. We validate the approach in an *in vitro* study, comparing T-cell activation and target-dependent cytotoxicity for a predicted-immunogenic PD-L1 binder and its deimmunized variant. Designed as a modular optimization layer, the framework integrates into existing generative design workflows without modifying the underlying models.

Using this framework, we systematically profiled 345 binders designed by three modern generative models against 23 cancer-relevant targets across 20 reference populations. We found that predicted immunogenicity differed systematically among generative models but exhibited broad consistency across populations, suggesting a predominant contribution from binder-intrinsic sequence properties. Incorporating the self-tolerance adjustment substantially reshaped the predicted immunogenicity landscape, particularly for RFdiffusion/ProteinMPNN binders, which contained a greater abundance of peptides resembling endogenous human protein sequences. Allele-level attribution further identified recurrent contributions from A*02:01 and revealed significant enrichment of HLA-A*02:01-compatible sequence motifs beyond that expected from amino acid composition alone, consistent with the periodic organization of hydrophobic residues in amphipathic α-helices. Systematic sequence redesign of PD-L1 and EGFR binders demonstrated that a small number of targeted substitutions could substantially reduce predicted immunogenicity while generally preserving target binding capability. *In vitro* testing of a deimmunized PD-L1 binder reduced CD25+ T-cell activation without detectable loss of target-dependent cytotoxicity. Together, these findings establish immune compatibility as an interpretable and actionable engineering objective and expand generative protein design beyond conventional structural and functional optimization.

## Results

### An immune-aware framework maps predicted HLA-I-mediated immunogenicity

Our sequence-based framework converts designed binder sequences into allele-, population-, and aggregate-level measures of predicted immunogenicity (Figure 1). For each input binder, the framework enumerates overlapping peptide windows across the full sequence. The primary HLA-I screening uses 9-mer peptides while retaining peptide length as a configurable parameter for sensitivity analysis. This sliding window scan is intended to identify sequence-encoded immunogenicity in an exhaustive way.

**Figure 1.**
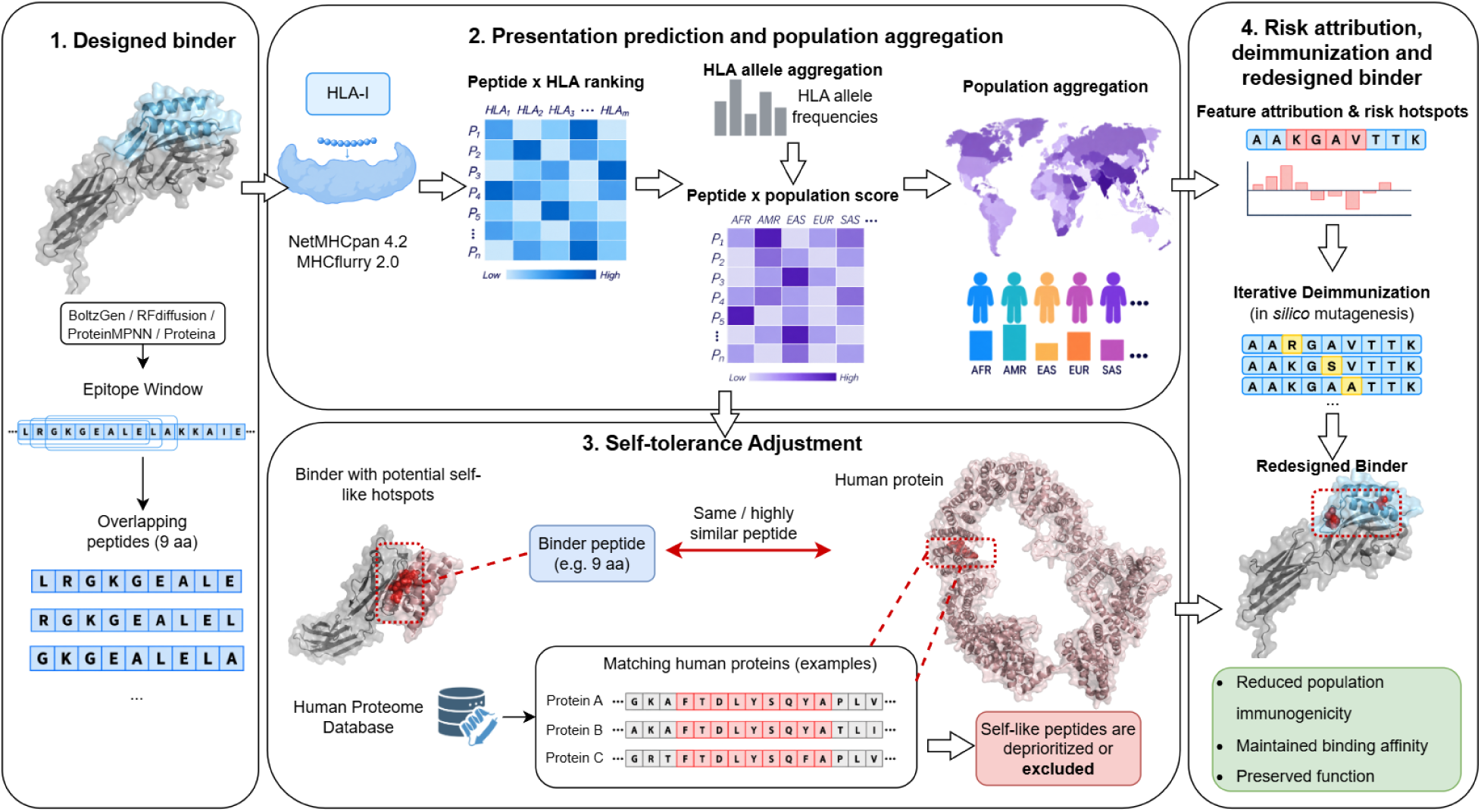
Overview of the immunogenicity screening framework. The framework scans input protein sequences with NetMHCpan 4.2 and MHCflurry 2.0 for presentation against a panel of HLA-I alleles. The presentation rankings are filtered through self-tolerance adjustment and aggregated into population-level and then binder-level scores. Finally, deimmunization is performed through iterative selected mutations.

Each peptide set is scored separately with NetMHCpan and MHCflurry against a defined HLA allele panel. NetMHCpan reports percentile ranks normalized relative to background peptide distributions, whereas MHCflurry provides an independent presentation model incorporating antigen-processing information.^45,46^ Predictor outputs are thresholded at 0.5% to construct peptide-by-HLA presentation matrices. Population-specific HLA allele frequencies from the Allele Frequency Net Database (AFND)^44^ are then used to calculate a score for each peptide in each reference population. After the human-proteome-based self-tolerance adjustment, the five highest peptide scores are averaged to obtain each binder’s population-specific score. An optional aggregate score weights these binder scores by estimated reference population sizes. This modular scoring procedure can evaluate sequences from different generative workflows without retraining their underlying models.

To ensure that aggregation of HLA- and population-level scores does not bury HLA presentation signal, we used an epitope-recovery task to assess whether the scoring framework still prioritizes experimentally validated epitopes. Experimentally validated epitopes and their source proteins were curated from literature-supported records. For each epitope, we retrieved its source protein, generated every peptide of the matching screening length, and scored all candidate peptides with our framework. The epitope’s within-protein percentile ranks in terms of population-weighted aggregate immunogenicity score was computed and compared to random ranking (Supplementary Figure 1A). To quantitatively measure the enrichment of literature epitopes, we computed the area under the accumulation curve (AUAC). The accumulation curves rose sharply above the random-recovery diagonal, indicating strong enrichment of experimentally validated epitopes near the highest-risk end of the within-protein ranking (Supplementary Figure 1B). NetMHCpan and MHCflurry achieved an AUAC of 0.94 and 0.97, respectively, corresponding to mean normalized epitope ranks of approximately 6.0% and 2.9%. This demonstrates that our framework readily prioritizes experimentally validated epitopes, retrieving the majority of literature epitopes early among all candidate peptides in their respective source proteins.

### Self-tolerance adjustment reshapes model-dependent immunogenicity profiles

Having established that the framework prioritizes known epitopes within their source proteins, we next evaluated a panel of 345 de novo binders generated against 23 human protein targets (Supplementary Table 1). The panel included five binders per target from each of three generative workflows, including BoltzGen,25 Proteina Complexa,26 and RFdiffusion followed by ProteinMPNN sequence design,21,47 totaling 115 binders from each. The last workflow combines backbone generation with sequence design, a widely used strategy for de novo binder discovery in protein design tasks.^21,48,49^ For each binder, we computed HLA-I immunogenicity scores across 20 NMDP reference populations using HLA-I allele frequencies from AFND,^44^ with and without a self-tolerance adjustment based on human-proteome similarity. This adjustment assigns a score of zero to peptides that match a human-proteome sequence with at most one amino acid mismatch, deprioritizing them as potential hotspots. It is a conservative filter that utilizes sequence similarity as a proxy for self-tolerance, assuming that peptides identical or highly similar to human peptides are unlikely to elicit T-cell responses.^50^ Several designed PD-L1 binders contained such near-matches to human peptides (Figure 2A). We refer to these peptides as “self-similar.”

**Figure 2.**
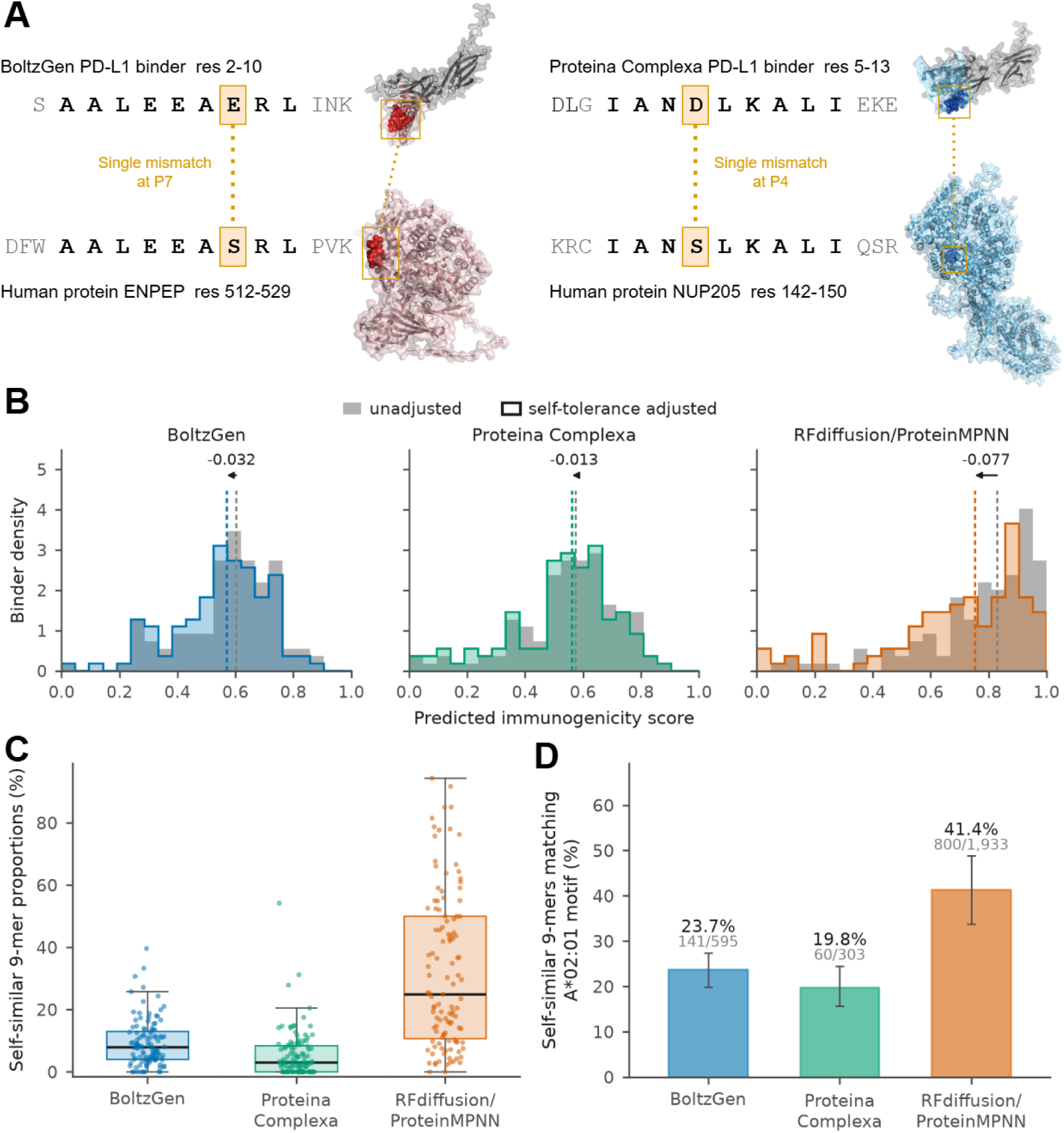
Self-tolerance adjustment modulates predicted binder immunogenicity profiles. A, Examples of de novo PD-L1 binders that contain sequences closely resembling self-peptides. B, HLA-I immunogenicity score distributions for binders designed by three generative models with and without self-tolerance adjustment (n = 115 for each generative model). Vertical dashed lines represent median scores. C, Proportion of peptides in binders that match self-peptides with at most one amino acid mismatch. D, Proportion of self-similar peptides that are compatible with A*02:01 binding motif. Error bars represent 95% confidence intervals generated with studentized bootstrapping by randomly resampling binders 100,000 times.

Without self-tolerance adjustment, BoltzGen and Proteina Complexa binders had similar aggregate HLA-I immunogenicity score distributions, with median scores of 0.602 and 0.575, respectively. RFdiffusion/ProteinMPNN binders showed significantly higher scores (median = 0.830, Benjamini-Hochberg (BH)-adjusted q < 0.0001 between RFdiffusion/ProteinMPNN and both BoltzGen and Proteina Complexa), indicating greater predicted HLA-I-mediated immunogenicity (Figure 2B). Applying the self-tolerance adjustment shifted all three distributions toward lower scores for all three generative models, with the largest change for RFdiffusion/ProteinMPNN (0.830 to 0.753), compared with smaller decreases for BoltzGen and Proteina Complexa (Figure 2B). RFdiffusion/ProteinMPNN still retained the highest median score after adjustment. Thus, its higher unadjusted scores can be partially attributed to the presence of self-similar peptides.

To investigate this difference, we quantified the proportion of self-similar 9-mer windows in each binder. RFdiffusion/ProteinMPNN binders contained a significantly higher fraction of self-similar peptides than binders generated by the other two models (BH-adjusted q < 0.0001 between RFdiffusion/ProteinMPNN and both BoltzGen and Proteina Complexa), with considerable heterogeneity among individual binders (Figure 2C; standard deviation = 7.4 for BoltzGen and Proteina Complexa, 24.6 for RFdiffusion/ProteinMPNN). We further examined whether these self-similar peptides contained sequence patterns compatible with A*02:01, a common allele in human and the most frequent HLA subtypes targeted in HLA-based therapeutics trials.^51^ Among self-similar 9-mers, 41.4% of RFdiffusion/ProteinMPNN binders matched the simplified A*02:01 anchor motif, compared with a significantly lower proportion for BoltzGen (23.7%; BH-adjusted q = 0.0003) and for Proteina Complexa (19.8%; BH-adjusted q = 0.0001; Figure 2D). These observations suggest that RFdiffusion/ProteinMPNN generates more human-proteome-like peptide sequences, including a greater proportion compatible with A*02:01 motif, which contributes to its larger score shift self-tolerance adjustment. More broadly, these results demonstrate that presentation-based screening alone systematically overstates the immunogenicity of de novo binders, with the magnitude of overestimation varying among generative workflows.

Finally, we examined the robustness of binder-level scores to the number of highest-risk peptides included in the aggregation (k). Increasing k from 1 to 10 shifted absolute scores downward, as progressively lower-risk peptides entered the average. Median-centered score distributions remained similar (Supplementary Figure 2A), and binder rankings were strongly concordant across k values, particularly for k = 3, 5, and 10 (Supplementary Figure 2B). Candidate prioritization was therefore less sensitive to this aggregation choice than the absolute score values. We retained k = 5 in subsequent analyses to summarize multiple potential hotspots while reducing dependence on a single extreme peptide.

### Predicted binder risk is broadly conserved across populations

We next investigated how population HLA allele frequencies affect the predicted binder immunogenicity (Figure 3A). We computed population-weighted immunogenicity scores for all 345 binders, generating a binder-by-population score matrix. Representative subsets of this matrix illustrate the variation in predicted immunogenicity both among binders and across populations (Figure 3B), allowing us to examine the relative contributions of binder sequences and population HLA composition to the predicted immunogenicity.

**Figure 3.**
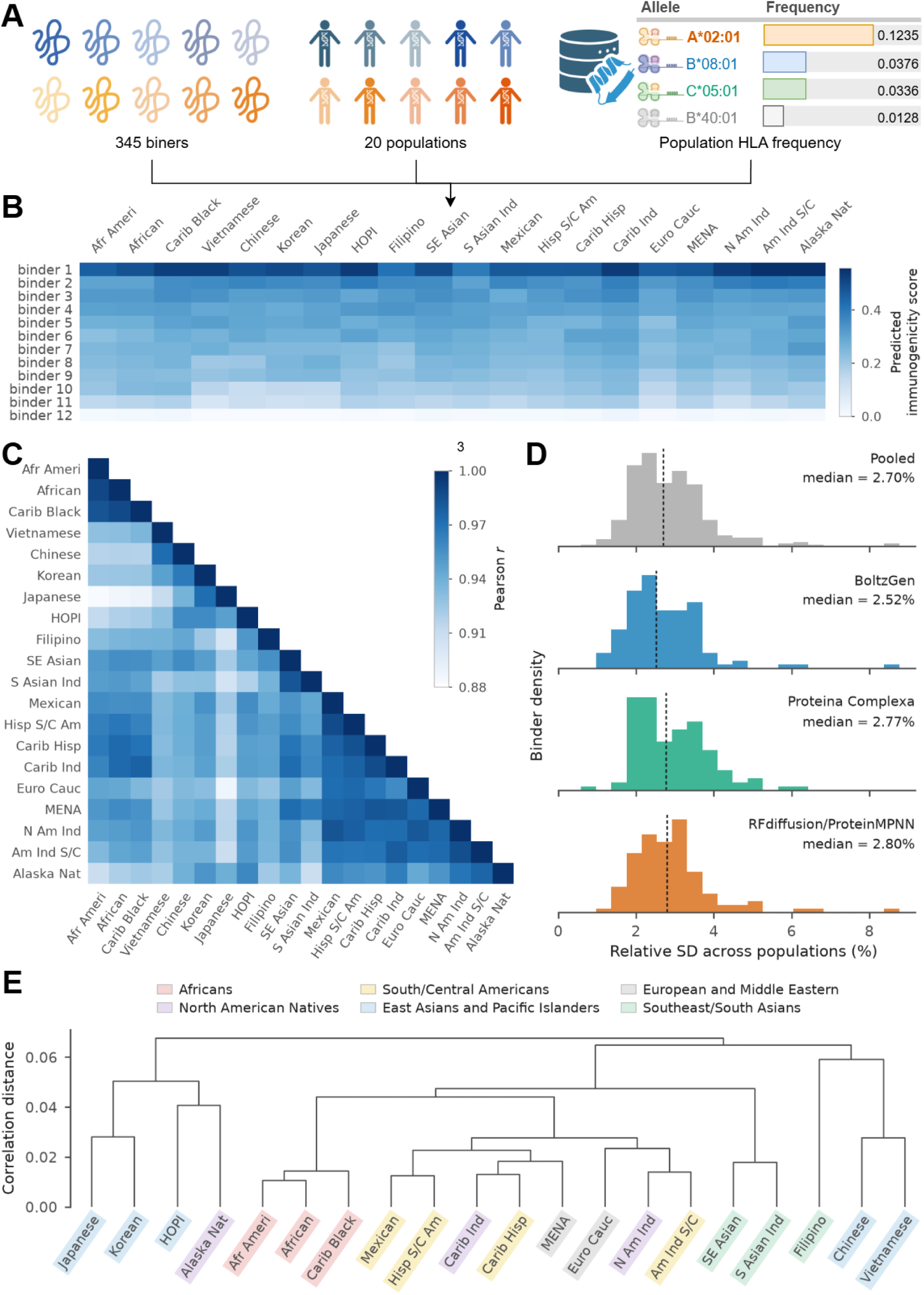
Concordance in binder immunogenicity scores among reference populations. A, Workflow schematic of population-level binder immunogenicity variation analysis. B, Immunogenicity scores of 12 randomly selected binders in 20 reference populations. C, Correlation among the 20 reference populations in terms of binder immunogenicity scores. D, Relative standard deviation of binder immunogenicity scores across populations for the three generative models and for the pooled binder set. E, Hierarchical clustering of reference populations based on immunogenicity scores. Population name abbreviations for B, C, and E: Afr Ameri: African American pop 2; Alaska Nat: Alaska Native or Aleut; Am Ind S/C: American Indian South or Central America; Carib Black: Caribbean Black; Carib Hisp: Caribbean Hispanic; Carib Ind: Caribbean Indian; Euro Cauc: European Caucasian; Hisp S/C Am: Hispanic South or Central American; HOPI: Hawaiian or other Pacific Islander; MENA: Middle Eastern or North Coast of Africa; N Am Ind: North American Amerindian; SE Asian: Southeast Asian; S Asian Ind: South Asian Indian.

To quantify the consistency of immunogenicity profiles across populations, we calculated pairwise Pearson correlations of binder scores among the 20 populations and examined the relative standard deviation (RSD) of each binder’s scores across populations. Pairwise Pearson correlation coefficients mostly exceeded 0.90 (Figure 3C), indicating that the relative ordering of binders in terms of predicted immunogenicity is preserved. Each binder’s score varied little across populations regardless of the generative workflow, with median RSDs of 2.52%, 2.77%, and 2.80% for BoltzGen, Proteina Complexa, and RFdiffusion/ProteinMPNN, respectively (Figure 3D). These findings demonstrate that predicted immunogenicity profiles are highly conserved across populations despite their diverse HLA compositions, suggesting that binder-intrinsic sequence features explain much of the variation in predicted immunogenicity risk. Importantly, this consistency suggests that immunogenicity screening of binders is largely transferable across populations.

Within this broadly conserved landscape, population-specific differences showed ancestry-related patterns. Both correlation matrix (Figure 3C) and hierarchical clustering of the population score profiles (Figure 3E) revealed structured similarities associated with geographic distribution and ancestry. For example, the three African-ancestry reference populations formed a tight cluster, as did several East Asian populations, including Vietnamese and Chinese, and Korean and Japanese. Several South and Central American populations also exhibited highly similar immunogenicity profiles. These patterns are consistent with shared HLA allele-frequency patterns among related populations,^43,52^ suggesting that differences in HLA composition introduce modest but systematic variation in predicted binder immunogenicity. Thus, while the overall immunogenicity landscape remains highly conserved across populations, our framework retains the resolution to distinguish population-specific immunogenicity profiles, supporting its application to both broad immunogenicity screening and population-informed binder evaluation.

### Amphiphilic α-helices favored by generative workflows introduce elevated immunogenicity

To identify the underlying determinants of predicted binder immunogenicity, we decomposed the population-level immunogenicity profiles into contributions from individual HLA-I alleles (Figure 4A). For each population, allele contributions were quantified by combining allele frequencies with abundance of corresponding presenting peptides across the generated binders (Figure 4B). This analysis identified alleles with both frequent predicted presentation and high prevalence in the panel of reference populations. Although leading alleles varied across populations, several alleles repeatedly contributed strongly, such as A*02:01, B*08:01, B*40:01, C*07:01, C*05:01, and C*02:02. Among these, A*02:01 was particularly prominent, reflecting both its relatively high frequency in several reference populations and the abundance of compatible binder peptides.

**Figure 4.**
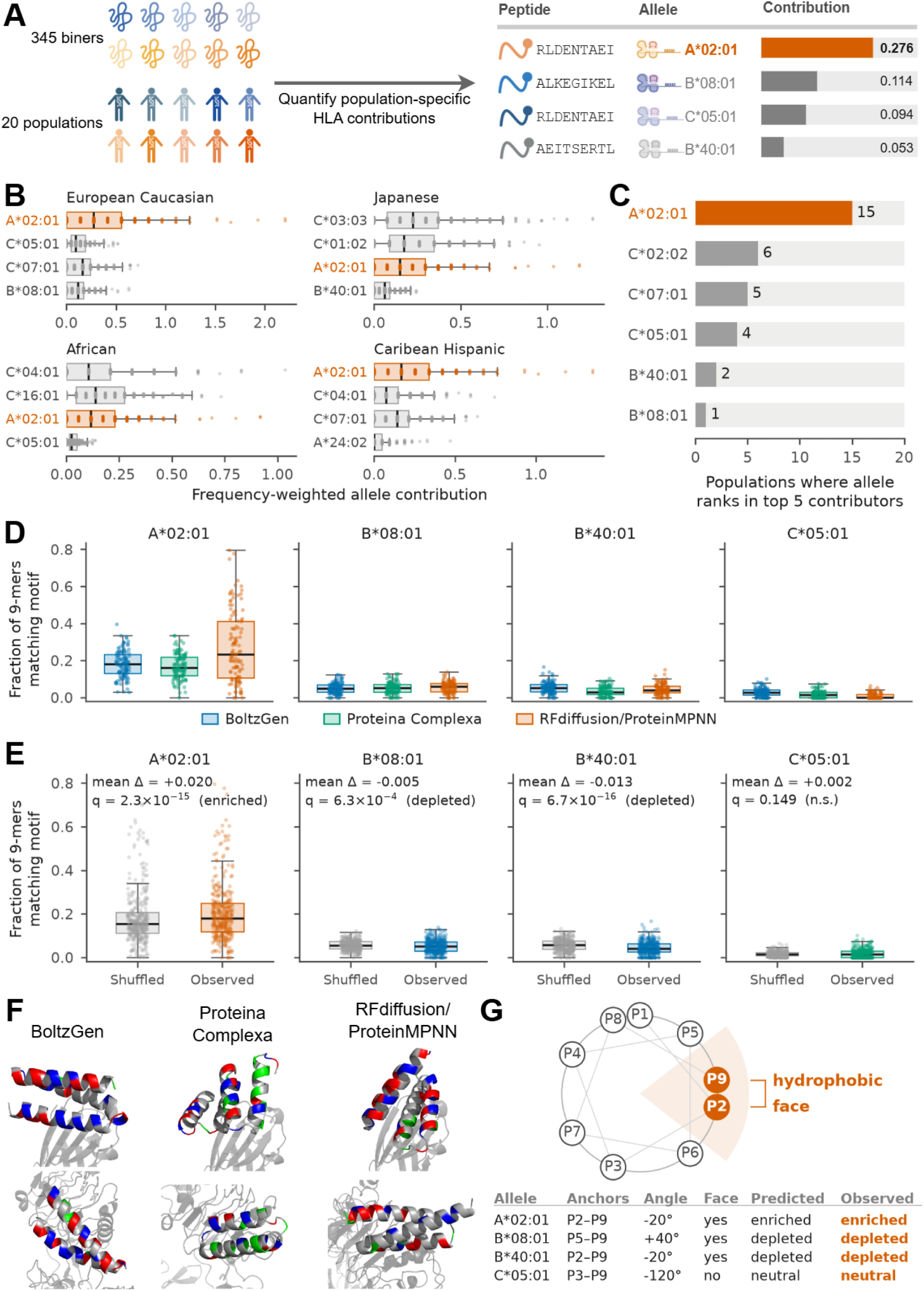
Enrichment and depletion of HLA-I allele motifs in de novo binders and the underlying structural basis. A, Workflow schematic of top contributing allele discovery and motif frequency analysis. B, Example top contributing HLA alleles in four reference populations from distinct ancestries. C, Prevalence of a few example HLA alleles among reference populations. D, Frequencies of binding motifs of four top contributing HLA alleles in 345 binders. E, Comparison of binding motif frequencies of four HLA alleles in binders with randomly shuffled sequences retaining amino acid compositions. F, Example structures of target-binder complexes predicted by AlphaFold 3 for both PD-L1 and EGFR targets. In each subplot, the target is greyed out in the background. Amino acids in binders are color-coded according to their chemical property: grey: nonpolar; green: polar; blue: positively charged; red: negatively charged. G, Schematic illustration of sequence-structural relation in a 9-mer peptide from an α-helix demonstrating that its P2 and P9 anchors are on the same face of the α-helix.

To understand the sequence determinants underlying these contributions, we examined the binding motifs of four representative alleles with distinct anchor residue preferences: A*02:01, B*08:01, B*40:01, and C*05:01 (Figure 4C). Although all four alleles prefer hydrophobic residues at the C-terminal P9 position, they have different second anchor residues: A*02:01 favors hydrophobic residues at P2, B*40:01 favors negatively charged residues at P2, B*08:01 favors positively charged residues at P5, and C*05:01 favors negatively charged residues at P3. We quantified the frequencies of these simplified motifs in the panel of 345 binders and found that A*02:01-compatible patterns were much more prevalent than those of the other alleles (Figure 4D). Notably, RFdiffusion/ProteinMPNN binders showed higher frequencies of A*02:01 motifs than those of BoltzGen (BH-adjusted q = 0.0006) or Proteina Complexa (BH-adjusted q < 0.0001). This result provides a sequence-level explanation for the elevated immunogenicity observed in RFdiffusion/ProteinMPNN binders (Figure 2B) and suggests that different generative models produce different HLA-relevant sequence patterns.

We next investigated whether motif frequencies of these four alleles could be explained by amino acid composition alone or reflected higher-order sequence organization. For each binder, we generated 1,000 randomly shuffled sequences preserving the length and original amino acid composition, and compared their motif frequencies with those of the original sequence (Figure 4E). A*02:01 motifs were significantly enriched in the generated binders relative to their shuffled counterparts (BH-adjusted q < 0.0001), whose mean difference of +0.020 translates to approximately one extra motif-matching peptide per binder. In contrast, B*08:01 and B*40:01 motifs were significantly depleted (mean differences = −0.005 and −0.013, respectively; BH-adjusted q < 0.0001 for both). C*05:01 motifs showed no significant difference from shuffled sequences (Figure 4D; BH-adjusted q = 0.149); in fact, 56 out of the 345 binders had the same C*05:01 motif frequencies with their shuffled counterparts. These contrasting patterns indicate that residue order, in addition to composition, contributes to the motif frequencies of the generated binders.

To explore the structural basis of this motif enrichment bias, we mapped residue physicochemical properties onto representative binder-target complexes for PD-L1 and EGFR, whose structures were predicted by AlphaFold 3^53^ (Figure 4F). Across the examined structures, hydrophobic residues frequently occupied inward-facing surfaces of α-helices, whereas polar and charged residues were more commonly exposed to the outside surfaces. This arrangement is characteristic of amphipathic α-helices in globular proteins, which contribute to protein stability via hydrophobic effect.^54–56^ Because an α-helix completes a turn every ∼3.6 residues, each successive residue is rotated by approximately 100°, and residues separated by three, four or seven positions project from the same helical face (Figure 4G). The P2 and P9 anchor positions of A*02:01-compatible 9-mers are separated by seven residues (700°, or -20° after a full rotation), allowing hydrophobic residues on the same helical surface to simultaneously satisfy both anchor preferences. Conversely, the B*08:01 and B*40:01 motifs put charged and hydrophobic residues on the same helical face, and are thus disfavored. The C*05:01 motif, whose P3 and P9 anchors sit on different helical faces (-120°), is not restricted by polarity and showed no significant enrichment or depletion (Figure 4G). This provides a structural explanation for the enrichment of A*02:01 motifs beyond that expected from amino acid composition alone. This mechanism also helps explain the elevated immunogenicity in RFdiffusion/ProteinMPNN binders (Figure 2B), as it is known that RFdiffusion preferentially generates α-helices^48,57^ and ProteinMPNN preferentially assigns certain amino acids, especially alanine, the latter also observed in our set of binders (Supplementary Figure 3).^58,59^ Overall, our findings suggest that sequence patterns favoring stable, amphipathic protein structures can inadvertently lead to elevated immunogenicity. Such effects reveal an important connection between generative protein design and immunogenicity, providing a mechanistic basis for incorporating HLA motif considerations into future binder design strategies.

### Targeted sequence redesign reduces predicted binder immunogenicity

Having identified sequence features associated with predicted immunogenicity, we next evaluated targeted sequence modifications to reduce this risk. We generated two further sets of 500 binders targeting each of PD-L1 and EGFR and selected the ten most immunogenic binders for each target (Figure 5A; Supplementary Table 2). We implemented an iterative deimmunization strategy in which the most immunogenic peptide was identified at each iteration, and amino acid substitutions at its P9 position were evaluated in a beam-search manner to select the candidate producing the greatest improvement in the immunogenicity score (Figure 5B). Each successive substitution greatly reduced predicted immunogenicity for most binders, with median reductions of 0.091, 0.094, and 0.129 for PD-L1 and 0.117, 0.142, and 0.149 for EGFR at first, second, and third step, respectively, resulting in a total median reduction of 0.314 for PD-L1 and 0.408 for EGFR (Figure 5C). Although the magnitude varied among individual binders, 18 out of 20 achieved a reduction exceeding 0.2 (approximately one standard deviation in the distribution of scores for the earlier panel of 345 binders). These results indicate that predicted immunogenicity is often concentrated in a small number of sequence hotspots that can be modified through targeted substitutions, demonstrating the potential for efficient sequence-level deimmunization of de novo binders.

**Figure 5.**
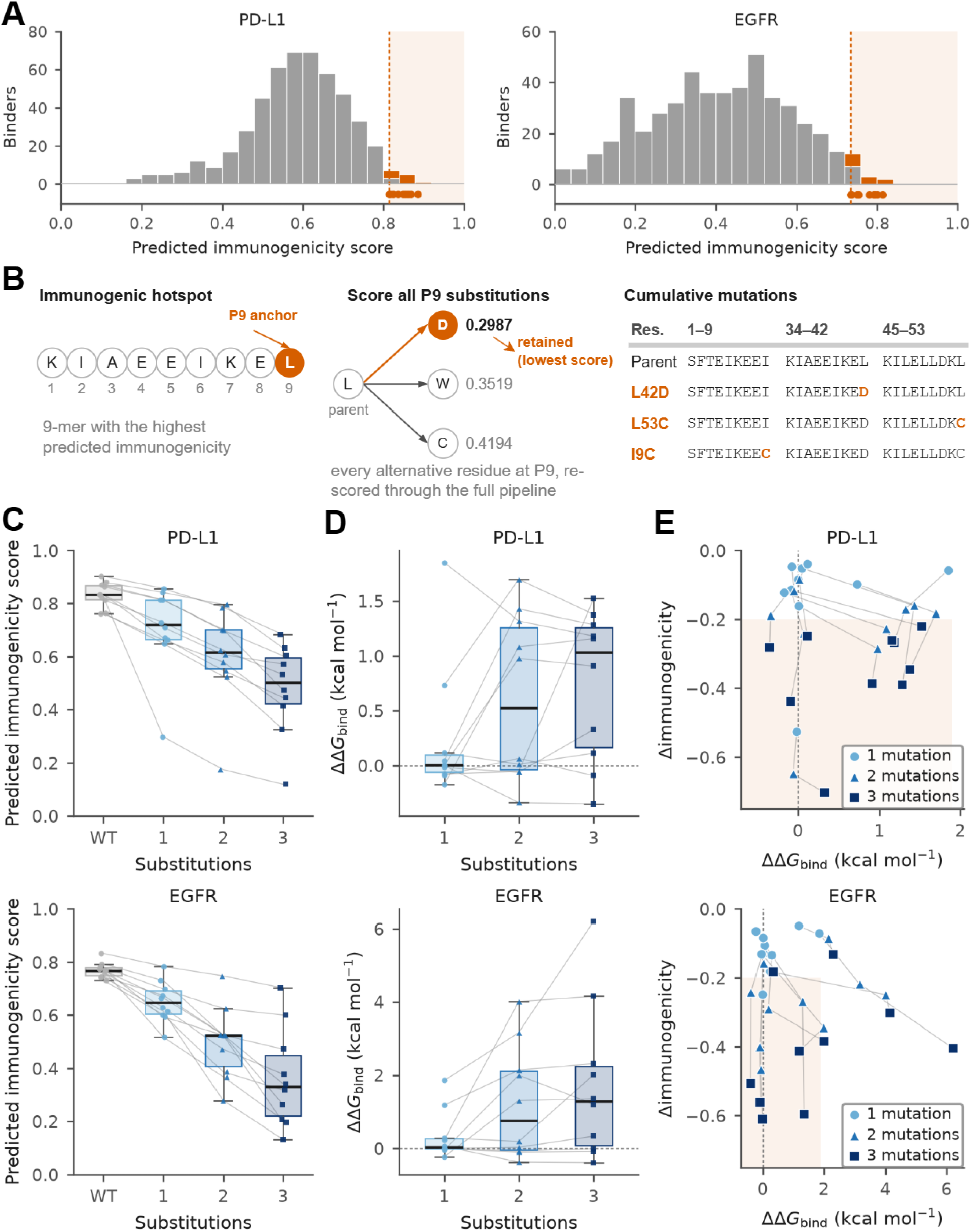
Deimmunization-induced shifts in binder immunogenicity scores and binding energy. A, Selection of most immunogenic binders from the pool of 500 additional binders generated for each of PD-L1 and EGFR. B, Workflow schematic of deimmunization. C, Deimmnunization reduced immunogenicity scores of selected binders targeting PD-L1 (top) and EGFR (bottom). Each binder’s trajectory is connected by gray lines. D, Deimmunization modestly increased binding energy of the selected binders targeting PD-L1 (top) and EGFR (bottom) as computed by FoldX. E, Large reductions in predicted immunogenicity were mostly achieved at small binding-energy penalties that are within FoldX’s prediction uncertainty for PD-L1 (top) and EGFR (bottom) binders. The region corresponding to large immunogenicity reduction (< -0.2 score shift) and small energy penalty (< 1.9 kcal/mol) is colored in light red.

We next assessed whether reduced predicted immunogenicity could be achieved without compromising binder function. We evaluated mutation-induced changes in target-binding free energy (ΔΔG_bind_) using FoldX^60^ with matched wild-type and mutant target-binder structures following an established protocol.^61^ Predicted ΔΔG_bind_ penalty accumulated alongside the immunogenicity reduction, reaching a median of 1.03 kcal/mol for PD-L1 and 1.27 kcal/mol for EGFR binders after three substitutions (Figure 5D). For both targets, the first substitution delivered only a tiny median energy penalty, 0.00 kcal/mol for PD-L1 and 0.03 kcal/mol for EGFR. Moreover, larger immunogenicity reductions were not necessarily accompanied by higher energy cost. Out of the five binder variants with the largest immunogenicity reduction regardless of number of substitutions, three PD-L1 and four EGFR binder variants in fact exhibited slightly negative ΔΔG_bind_ change, indicating no measurable disruption to target binding.

To quantitatively assess the tradeoff between immunogenicity reduction and ΔΔG_bind_ cost, we counted binder variants that simultaneously achieved a large immunogenicity score reduction of at least 0.2 and a small ΔΔG_bind_ penalty of at most 1.9 kcal/mol. The threshold for ΔΔG_bind_ was set at 1.9 kcal/mol because reported uncertainties of FoldX-computed ΔΔG_bind_ range from 1.9 to 3.5 kcal/mol, and we selected the most conservative value out of these.^62–67^ At two substitutions, 4 of 10 PD-L1 and 5 of 10 EGFR binders satisfied both criteria, while at three substitutions, all PD-L1 binder and 5 EGFR binders were within the thresholds (Figure 5E). The remaining EGFR binders reached the immunogenicity target at higher energy cost, indicating that ΔΔG_bind_ penalty rather than achievable immunogenicity reduction is the limiting constraint. These results suggest that it is entirely possible to achieve large reduction in immunogenicity at a low cost of binding free energy. Deimmunization is thus a tractable multiobjective problem in which significant reduction in predicted immunogenicity can be achieved through targeted sequence modifications without significant binding energy cost.

### Deimmunization reduces CD25+ T-cell activation while retaining binding-dependent cytotoxicity

To experimentally evaluate the immunogenicity predictions and deimmunization strategy, we selected two PD-L1 binders, one predicted to have high immunogenicity and the other low immunogenicity, from the pool of 500 generated binders. The high-immunogenicity binder subsequently underwent three targeted mutations to generate a deimmunized variant, yielding three binders for comparison: high-immunogenicity, low-immunogenicity, and deimmunized binders (Figure 6A). PD-L1-binder complex structures predicted by AlphaFold 3 showed predominantly high-confidence modeled regions across all three binders, suggesting that the designed binders are all likely functional (Figure 6B). These binders were then evaluated experimentally to determine whether the predicted differences in immunogenicity were reflected in cellular immune activation and whether deimmunization preserved binder function.

**Figure 6.**
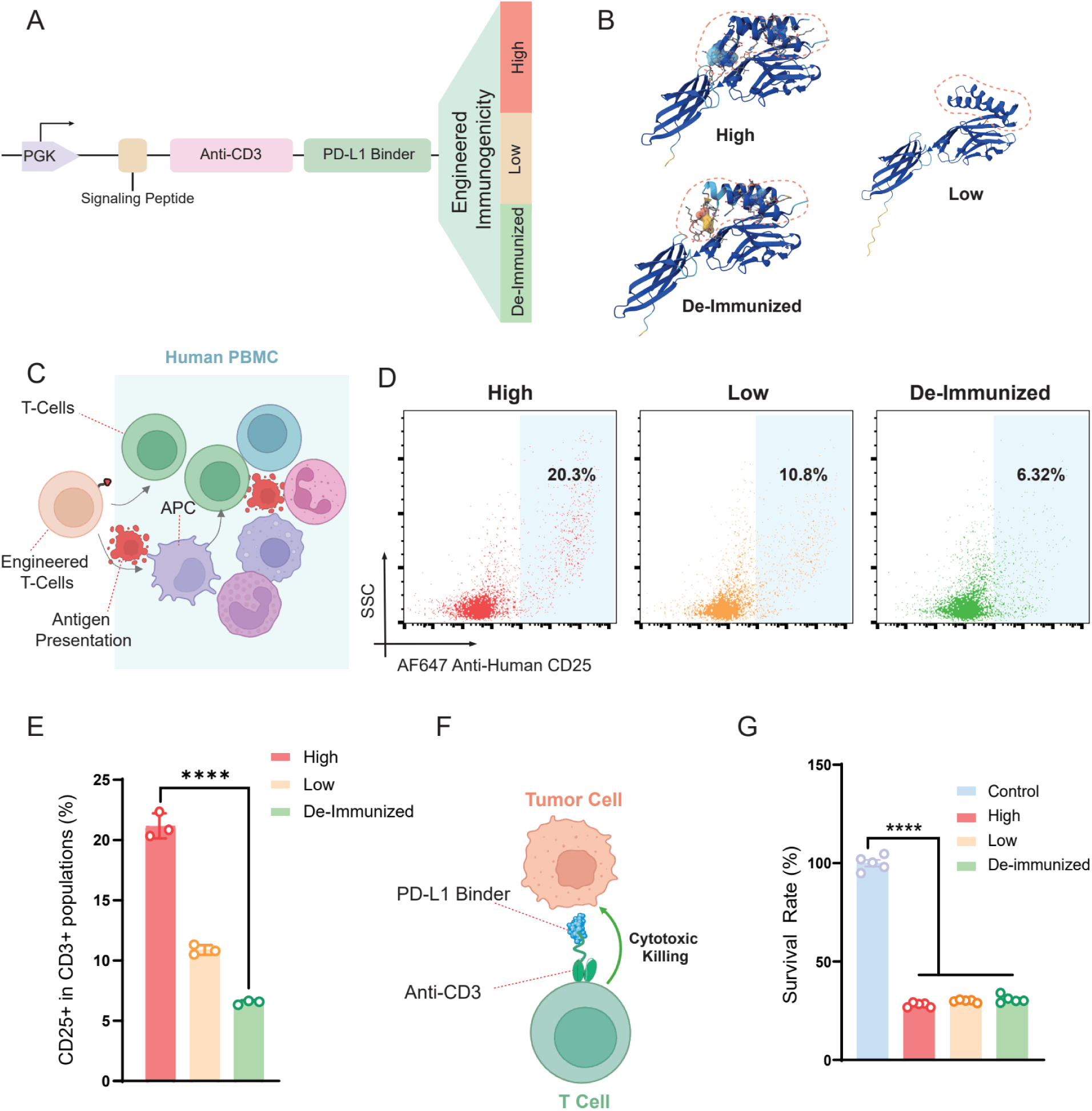
Deimmunization reduces T-cell activation while retaining cytotoxicity. A, Schematic of the expression construct encoding a BiTE with an anti-CD3 arm and a PD-L1-binding domain. B, AlphaFold 3-predicted PD-L1 complexes with the high-immunogenicity, low-immunogenicity, and deimmunized binders. Red dashed outlines mark the de novo binder regions. C, Schematic of the T-cell activation assay. T-cells isolated from a healthy donor’s PBMCs were engineered with each binder and co-cultured with PBMCs from the same donor. D, Representative flow-cytometry plots of AF647-conjugated anti-human CD25 staining. E, Quantification of CD25⁺ cells among CD3⁺ T-cells. Mean ± SEM; points represent independent biological replicates (n = 3 per group). One-way ANOVA, high-immunogenicity and deimmunized (****, P < 0.0001), high-immunogenicity and low-immunogenicity (P < 0.0001), and low-immunogenicity and deimmunized (P = 0.0005). F, Schematic of BiTE-mediated killing. G, U87-MG tumor-cell survival after 24 hours of co-culture at an effector-to-target ratio of 1:1. Mean ± SEM; points represent independent biological replicates (n = 5 per group). One-way ANOVA between control and each binder (****, P < 0.0001).

To assess T-cell activation, engineered T-cells expressing the corresponding binders were co-cultured with autologous peripheral blood mononuclear cells (PBMCs), and activation was quantified by CD25 expression within the CD3-positive T-cell population after three days (Figure 6C). Flow-cytometry analyses showed CD25-positive fractions of 21.1%, 10.9%, and 6.5% for the high-immunogenicity, low-immunogenicity, and deimmunized binders, respectively (Figure 6D). Quantitative analysis across experimental replicates confirmed that the high-immunogenicity binder induced the strongest T-cell activation whereas the low-immunogenicity binder showed reduced activation, and the deimmunized variant showed the lowest immune activation, at 30.8% of the high-immunogenicity version (Figure 6E). Notably, all three targeted mutations selected by the deimmunization procedure greatly reduced CD25 induction relative to the high-immunogenicity parental binder, consistent with the computationally predicted reduction in immunogenicity.

Having observed reduced T-cell activation, we next assessed whether the deimmunized binder retained its intended functional activity. The three binders were incorporated into a bispecific T-cell engager (BiTE) platform,^68^ in which an anti-CD3 arm recruits cytotoxic T cells while the PD-L1-binding arm recognizes tumor cells to promote target-dependent killing (Figure 6F). All three binder-containing constructs induced significant tumor cell cytotoxicity compared with the non-secreting control. Specifically, tumor-cell survival decreased from 100.0% in the control group to 27.9%, 30.0%, and 30.9% for the high-immunogenicity, low-immunogenicity, and deimmunized binder groups, respectively (Figure 6G). No statistically significant differences in tumor cell survival were detected among the three binders, indicating that deimmunization did not produce a detectable reduction in T-cell mediated cytotoxic activity. In conclusion, these experiments provide proof of concept that computationally guided deimmunization can reduce binder immunogenicity while retaining target-dependent functional activity, supporting the practical utility of incorporating immunogenicity assessment into de novo binder engineering.

## Discussion

Generative AI models have accelerated the discovery of de novo binders, with target binding as a central design objective.^15–19,21,22^ For therapeutic translation, immunological compatibility represents a complementary design objective, with potential immunogenicity influenced by population-specific HLA profiles.^43,52^ By applying our immune-aware framework, we found that predicted immunogenicity is linked to the sequence preferences of generative models and can be reduced through targeted redesign. By integrating HLA presentation, self-tolerance adjustment, and population HLA diversity, we identify these risks and translate them into actionable sequence modifications.

An important consideration in evaluating the immunogenicity of de novo binders is the distinction between HLA presentation and immune recognition, as peptides with high predicted presentation probability may nevertheless resemble human peptides and be subject to self-tolerance. Previous bioinformatics approaches have similarly incorporated human-proteome similarity to identify potentially self-similar epitopes.^28,35–37,69^ By incorporating a self-tolerance adjustment, our framework accounts for this additional dimension of immunogenicity and reveals differences among generative design strategies. Notably, RFdiffusion/ProteinMPNN binders exhibited the largest reduction in predicted immunogenicity following adjustment, accompanied by a greater abundance of self-similar peptides and a higher proportion of A*02:01 motifs among these peptides (Figure 2B-D). These observations suggest that sequence patterns favored by generative models can simultaneously match HLA motifs and resemble self-peptides. Consequently, presentation-based screening alone may overestimate the immunogenicity of certain binders, making human-proteome similarity an important consideration in candidate prioritization.

Beyond self-tolerance, our results reveal systematic variation in predicted immunogenicity across binder-generation workflows. The generative-model-associated difference was accompanied by enrichment of sequence motifs compatible with recurrent high-contribution alleles, particularly A*02:01 (Figure 4C-D). Composition-preserving sequence shuffling further showed that the elevated A*02:01 motif frequency reflected the positional organization of hydrophobic residues in addition to their overall abundance (Figure 4E). Because hydrophobic residues in the designed binders frequently occur on the same face of amphipathic α-helices (Figure 4F),^54,55^ structural constraints associated with stable compact proteins could inadvertently create peptide patterns favored by specific HLA alleles. More broadly, these results suggest that structural and sequence constraints imposed by generative protein design workflows can give rise to immunologically relevant sequence biases, and immunogenicity screening may therefore be most effective when incorporated directly into candidate generation and ranking.

Across populations with distinct HLA allele frequencies, individual binders retained similar aggregate scores, with median RSDs of 2.5–2.8%. This indicates that sequence-intrinsic features are major determinants of predicted immunogenicity profiles, while population HLA composition acts as a secondary modifier, and binders largely retain their relative risk ranking across populations. To the best of our knowledge, this is the first demonstration that predicted immunogenicity of de novo binders transfers across populations, and it has a practical consequence: a single screen may triage a binder panel for use across populations rather than being repeated for each. Stability of the aggregate score does not, however, extend to the contributing alleles beneath it. No allele ranks among the five largest contributors in all 20 populations. The highest-contributing allele differs by population, with A*02:01 leading in 11 of 20 populations and C*04:01 in 5. Because allele frequency affects peptide contribution and thus hotspot selection, sequence redesign is the step at which population HLA composition becomes consequential. While the deimmunization reported here optimized the population-weighted aggregate, the same framework can be directed at a specified population, and the divergence in allele attribution implies that the resulting substitutions would differ. The framework therefore supports two complementary uses: screening, which transfers across populations, and redesign, which can be targeted to one.

Another practical implication is that binder immunogenicity was often concentrated in a small number of hotspots and could be largely reduced with only a few targeted mutations.^28,36,37,70^ Importantly, reduction in predicted immunogenicity was achievable with preservation of binder function, suggesting that these objectives are at least partially separable. This is consistent with the broader principle of protein deimmunization as a multiobjective optimization problem,^36,38,70^ but extends it to de novo binders produced by modern generative-design workflows. The experimental PD-L1 example further supports that this separation can persist beyond computational scoring: the deimmunized binder showed markedly reduced T-cell activation while retaining target-dependent cytotoxic activity comparable to the parental one. These findings support incorporating immunogenicity directly into candidate sequence optimization instead of treating it exclusively as a downstream filter.

Several limitations remain. First, our framework does not explicitly consider proteasomal cleavage of the binder sequence. MHCflurry implicitly encodes cleavage probability into presentation prediction with its PS predictor. It is also possible to explicitly incorporate cleavage prediction, for example by NetChop, into the framework. In addition, the current framework focuses on HLA-I presentation, with opportunities to extend it to HLA-II presentation and explicit TCR recognition. HLA-II presentation is highly relevant to CD4 T-cell-dependent immunogenicity and will be an important extension of the framework.^71^ However, such an extension requires separate treatment of longer class-II peptides, HLA-DR/DQ/DP allele frequencies, and class-II-specific antigen-processing and population-genetic assumptions. TCR recognition presents a different challenge because TCR clonotypes are generated somatically and shaped by multiple factors such as HLA genotype and past antigen exposure,^72,73^ making it difficult to derive a “population-level” TCR frequency. Moreover, our framework approximates population-level presentation by marginal allele frequencies under an independence assumption. Classical HLA loci exhibit high linkage disequilibrium and population-specific multi-locus haplotypes,^43,52^ so this framework does not reproduce the exact joint distribution of HLA genotypes. The self-tolerance adjustment allows one position-blind mismatch, but mismatches at HLA or TCR anchors may create immunogenic residues, for example tumor neoantigens. More precise rules for sequence similarity may be needed to account for self-tolerance.

In conclusion, our findings revealed a link between generative protein design and predicted immunogenicity risk, and demonstrated how targeted sequence redesign can reduce immunogenicity while retaining functional activity. This provides a route toward integrating immune compatibility into generative protein design.

## Methods

### Binder generation

Binders were generated with BoltzGen, Proteina Complexa, and RFdiffusion plus ProteinMPNN. For the 345-binder panel, five binders per target per model were generated against 23 targets without filtering for ipTM to reflect unselected model outputs. The 500 PD-L1 and 500 EGFR binders used for deimmunization were generated with BoltzGen. Binder lengths were set to be 40 to 80 amino acids for all generative workflows.

### HLA allele frequency curation

HLA-I (A, B, C) allele frequencies were obtained from AFND.^44^ USA NMDP studies where at least one HLA locus has gold standard data were selected. Records were standardized to 4-digit HLA subtype resolution (for example A*02:01) by collapsing 8-digit and 6-digit alleles (for example A*02:01:01:01) into their parent alleles. HLA frequencies were renormalized to sum to 1 within each population/gene. For each retained population, the top 100 alleles by frequency were kept as the reference used for population-weighted scoring.

### Population size estimation

Population sizes for the 20 NMDP donor registry subgroups were estimated as the number of US residents belonging to each subgroup, consistent with the US NMDP origin of the allele frequency data. Estimates were derived from US Census Bureau or American Community Survey (ACS) data, since no published table reports sizes at this resolution directly. Depending on the subgroup, sizes were derived by (1) subtracting subpopulations already assigned to another NMDP group from a broader Census category, (2) cross-tabulating race by birthplace or ancestry using IPUMS ACS PUMS microdata, or (3) reassigning ethnicity-defined groups (e.g., Middle Eastern/North African) using Census ancestry tables. Five-year ACS estimates were used for stability in small subpopulations. Resulting estimates ranged from ∼57,000 to 192 million individuals across 20 subgroups.

### Immunogenicity screening framework

For each binder sequence, candidate peptides are generated with a sliding window of length 9 and a stride of one amino acid. Each peptide is evaluated for presentation against the same HLA-I allele panel using two independent predictors, namely NetMHCpan 4.2^46^ and MHCflurry 2.0 (v2.1).^45^ Predictors are applied separately throughout the scoring framework. Their peptide-by-allele outputs are retained for downstream scoring and attribution of predicted immunogenicity to individual peptides and HLA alleles.

Peptide-by-allele percentile ranks are converted to binary presentation indicators using a threshold of 0.5%. For each peptide, reference population, and HLA-I gene (A, B, or C), the frequencies of alleles meeting the presentation threshold are summed to obtain *F_j_*_,*p*,*g*_, where *j* denotes a peptide, *p* a population, and *g* an HLA gene. Allele frequencies are taken from the population-specific AFND reference panel described above.

For HLA-I, assuming Hardy–Weinberg equilibrium and independence among the HLA-A, HLA-B, and HLA-C loci, the population-specific peptide score is calculated across the HLA-A, HLA-B, and HLA-C genes as

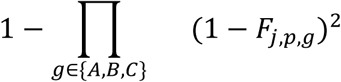

A higher score indicates a higher modeled likelihood of presentation. Because allele frequencies depend on the reference population, this calculation produces a peptide-by-population score matrix directly from the peptide-by-allele rank matrix.

Each 9-mer peptide is compared with contiguous sequences of the same length in the human proteome. A peptide is classified as self-similar if a human-protein sequence matches it with at most one amino-acid mismatch. The population-specific score of a self-similar peptide is set to 0.0 before binder-level aggregation so that it would not be prioritized as an immunogenicity hotspot.

For each binder and reference population, the binder’s population-specific score is the arithmetic mean of its five highest peptide scores:

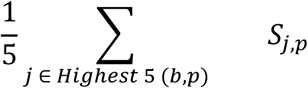

where *b* denotes a binder and *S_j_*_,*p*_ includes the self-tolerance adjustment. Consequently, peptide selection occurs after population-specific allele frequencies have been incorporated.

When a single summary across reference populations is required, population-specific binder scores are combined using estimated population sizes:

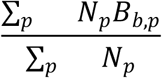

where *N_p_* is the estimated size of reference population *p*. This population-size weighting is distinct from the HLA allele frequencies used to calculate each peptide’s population-specific score. Aggregate scores are calculated separately for each predictor.

### HLA allele contribution

We identified the four most recurrent HLA alleles based on how often each appeared among the top three in target-level consensus rankings. For each target–population combination, HLA allele contributions were calculated by multiplying the number of peptide–allele records passing the presentation threshold (normalized percentile rank ≤ 0.5%) by the corresponding population-specific allele frequency. Frequency-weighted contributions were averaged across 23 targets within each population, followed by an unweighted average across 20 reference populations. NetMHCpan and MHCflurry were analyzed separately to compare their allele rankings. Four alleles (A*02:01, B*08:01, B*40:01, and C*05:01) with diverse binding motifs were selected for subsequent motif-frequency analysis.

### HLA motif enrichment analysis

Four HLA-I binding motifs were defined using simplified residue-specific rules: A*02:01 requires a nonpolar residue (L, I, M, F, V, or A) at both P2 and P9; B*08:01 requires R or K at P5 and a nonpolar residue at P9; B*40:01 requires E at P2 and a nonpolar residue at P9; and C*05:01 requires D at P3 and a nonpolar residue at P9.74 Candidate peptides were generated from the pool of 345 binders (5 binders per target per generative model, with 23 target and 3 generative models) by extracting all overlapping 9-mer windows from each binder using a stride of one amino acid.

For each binder and HLA motif, the observed motif fraction was calculated as the number of matching 9-mer windows divided by the total number of overlapping 9-mers. As a background control, 1,000 shuffled sequences were generated per binder by randomly permuting its amino acids while preserving sequence length and amino acid composition. Motif fractions were calculated for each shuffled sequence, and their mean was considered the motif fraction of that binder that arises from amino acid composition alone.

Differences between observed and corresponding shuffled motif fractions were assessed using two-sided Wilcoxon signed-rank tests at the binder level. Each binder contributed one paired observation, and no weighting by binder length was applied. P-values were adjusted for multiple testing using the Benjamini–Hochberg procedure. The pooled analysis combined binders across targets and generation models.

### Deimmunization

An iterative deimmunization procedure was applied to protein binders to reduce predicted HLA-I-mediated immunogenicity across reference populations. For this procedure, NetMHCpan and MHCflurry scores were averaged for each peptide–population pair. The initial score table was obtained from full screening and included the human-proteome similarity adjustment where applicable. During subsequent iterations, only rows corresponding to 9-mer windows overlapping the proposed mutation were updated for computational efficiency.

The deimmunization procedure used two objectives calculated across all peptide–population pairs: *J_Top_*_5_, the mean of the five highest scores, and *J_Mean_*, the mean of all scores. Candidates were ranked by higher *J_Top_*_5_ and then by *J_Mean_*. At each iteration, the 9-mer with the highest score across populations was selected as the hotspot. All 19 possible amino acid substitutions at its C-terminal P9 residue were evaluated, subject to a maximum Kyte-Doolittle hydrophobicity difference of 8.0 between the original amino acid and the substituted one. The hydrophobicity threshold was purposely loose to only guard against the most extreme physicochemical changes and include as many milder substitution options as possible. Only the P9 residue was mutated because most HLA-I alleles canonically have an anchor residue at P9.^75^ The three highest-ranked candidates were retained for comparison in a beam-search manner. A mutation was accepted if *J_Top_*_5_ increased by more than 10^−12^, or if its absolute change was at most 10^−12^ and *J_Mean_* increased by more than 10^−12^ for floating-point tolerance. The procedure terminated when the top-ranked candidate failed to meet this criterion, when *J_Top_*_5_ ≥ 1 − 10^−12^, or after a maximum of three iterations. The final sequence was the sequence with the lowest immunogenicity score in the beam, or the initial binder if no mutation was accepted.

### Molecular cloning and plasmid purification

DNA sequences encoding the synthetic binder constructs were synthesized as gene fragments amplified by PCR and cloned into the designated lentiviral transfer vector. The vector backbone and DNA inserts were prepared using restriction enzyme digestion and assembled using Gibson Assembly according to the manufacturer’s instructions. The assembled plasmids were transformed into chemically competent Escherichia coli and plated on LB agar containing Ampicillin for selection. Individual colonies were picked and cultured overnight in LB broth containing the appropriate antibiotic. Plasmid DNA was isolated using a plasmid miniprep kit. Correct assembly and sequence identity were confirmed by Sanger sequencing. Plasmid concentration and purity were determined using a NanoDrop spectrophotometer. Purified plasmids were stored at −20°C until use.

### Cell culture

Human U-87 MG glioblastoma cells and Lenti-X 293T human embryonic kidney cells were cultured in complete Dulbecco’s modified Eagle medium (DMEM) supplemented with 10% fetal bovine serum (FBS) and 1% penicillin–streptomycin (P/S). Primary human T cells were cultured in X-VIVO 15 medium supplemented with 5% FBS, 1% P/S, 50 μM 2-mercaptoethanol, and approximately 100 U/mL recombinant human interleukin-2 (IL-2). All cells were maintained at 37°C in a humidified incubator with 5% CO₂.

### Isolation of primary human T cells

Human peripheral blood mononuclear cells (PBMCs) were isolated from buffy coats obtained from the San Diego Blood Bank using lymphocyte separation medium. Primary human T cells were subsequently isolated from PBMCs using a Pan T Cell Isolation Kit according to the manufacturer’s instructions. Isolated T cells were cryopreserved in a freezing medium containing 90% FBS and 10% dimethyl sulfoxide (DMSO) until use.

### Lentiviral production

Lentiviral particles were produced by co-transfecting Lenti-X 293T cells with the transfer plasmid encoding the construct of interest and the second-generation packaging plasmids psPAX2 and pMD2.G. Transfection was performed using the ProFection Mammalian Transfection System according to the manufacturer’s instructions. At 48 h after transfection, the viral supernatant was collected and passed through a 0.45-μm PES or PVDF filter. Lentiviral particles were subsequently concentrated using Lenti-X Concentrator according to the manufacturer’s protocol. Transduction efficiency was determined by flow cytometry 3 days after lentiviral transduction.

### Flow cytometric analysis of T-cell activation

T-cell activation was assessed by flow cytometric analysis of surface-marker expression. Fluorophore-conjugated antibodies against CD3 (FITC-conjugated anti-CD3) and CD25 (Alexa Fluor 647-conjugated anti-CD25) were used to identify T cells and quantify CD25 expression within the CD3-positive population, respectively. Cells were washed and resuspended in 100 μL of staining buffer consisting of phosphate-buffered saline (PBS) supplemented with 1% FBS. Antibodies were added at the manufacturer-recommended concentrations, and samples were incubated on ice for the recommended duration. After staining, cells were washed three times and analyzed or sorted using a BD Accuri C6 flow cytometer. Flow cytometry data were analyzed using FlowJo software.

### Luciferase-based cytotoxicity assay

2×10^4^ firefly luciferase-expressing (Fluc⁺) U-87 MG cells were seeded in each well of a 96-well plate 3 h before the addition of T cells. Primary human T cells were then added at the indicated effector-to-target (E:T) ratios. Tumor cells cultured without T cells served as controls. Co-cultures were maintained for the indicated durations, typically 24 or 48 h. Residual tumor-cell viability was assessed using the ONE-Glo Luciferase Assay System according to the manufacturer’s instructions, and luminescence was quantified using a plate reader.

### Statistical analysis and plotting

T-cell activation and T-cell-mediated cytotoxicity were compared by one-way ANOVA in GraphPad Prism. All other statistical tests were implemented in NumPy and SciPy. Studentized bootstrapping (by binder, not by 9-mer windows; random see = 0, number of bootstrapping sample = 100,000) was performed to generate 95% confidence intervals for and to assess differences in proportion of self-similar 9-mer windows matching A*02:01 motif (Figure 2D). Model comparisons of motif fractions (Figure 4D) used two-sided Wilcoxon signed-rank test. Two-sided Wilcoxon rank-sum test was performed everywhere else. BH adjustment was applied to all P values in pairwise multitesting, denoted as q in main text. Figures were generated with Python’s matplotlib package, BioRender, draw.io, and Adobe Illustrator.

---

**Supplementary Figure 1.**
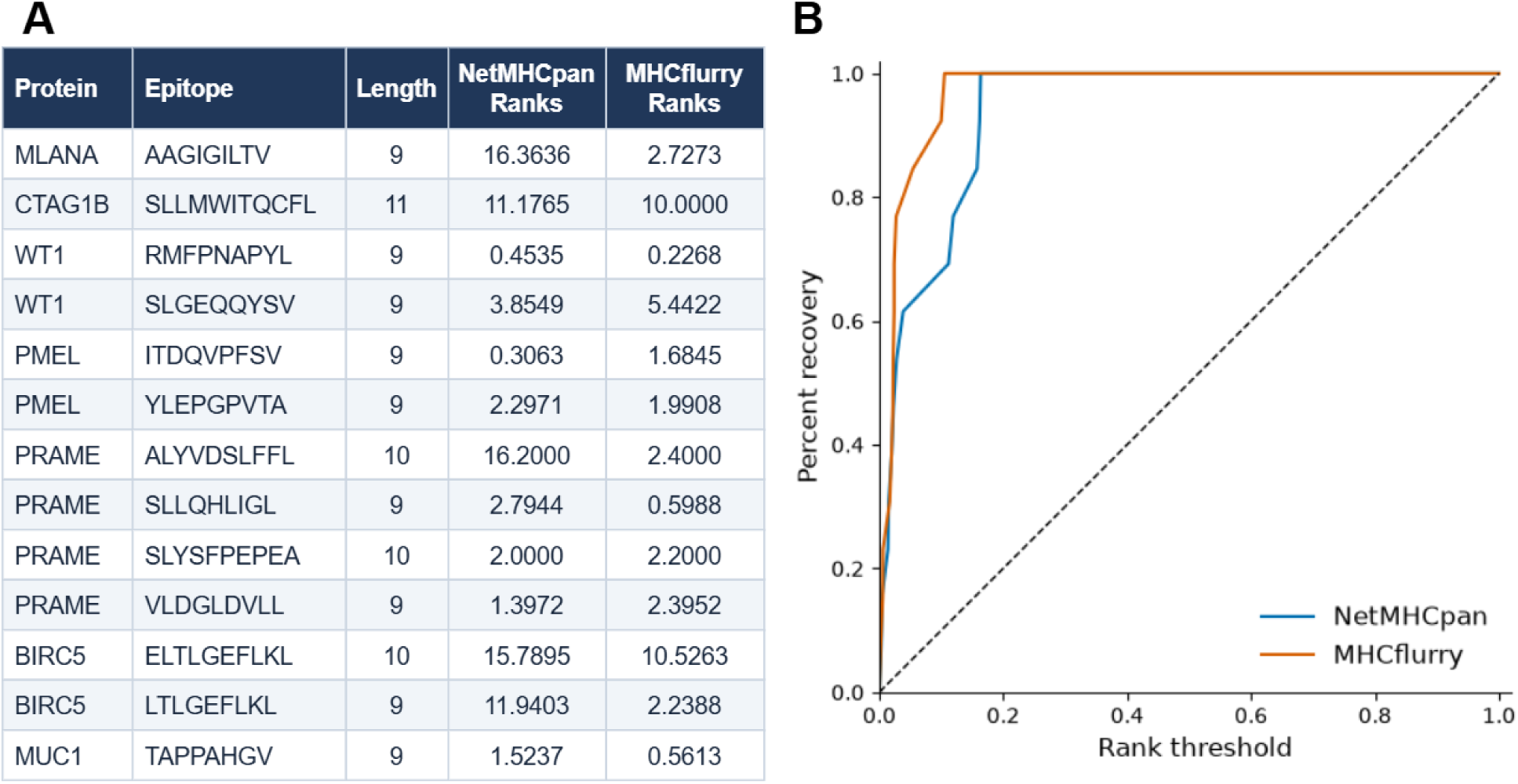
A, Percentile rankings of immunogenicity scores of experimentally validated epitopes against all candidate peptides in their respective source proteins. B, Accumulation curve for epitope recovery.

**Supplementary Figure 2.**
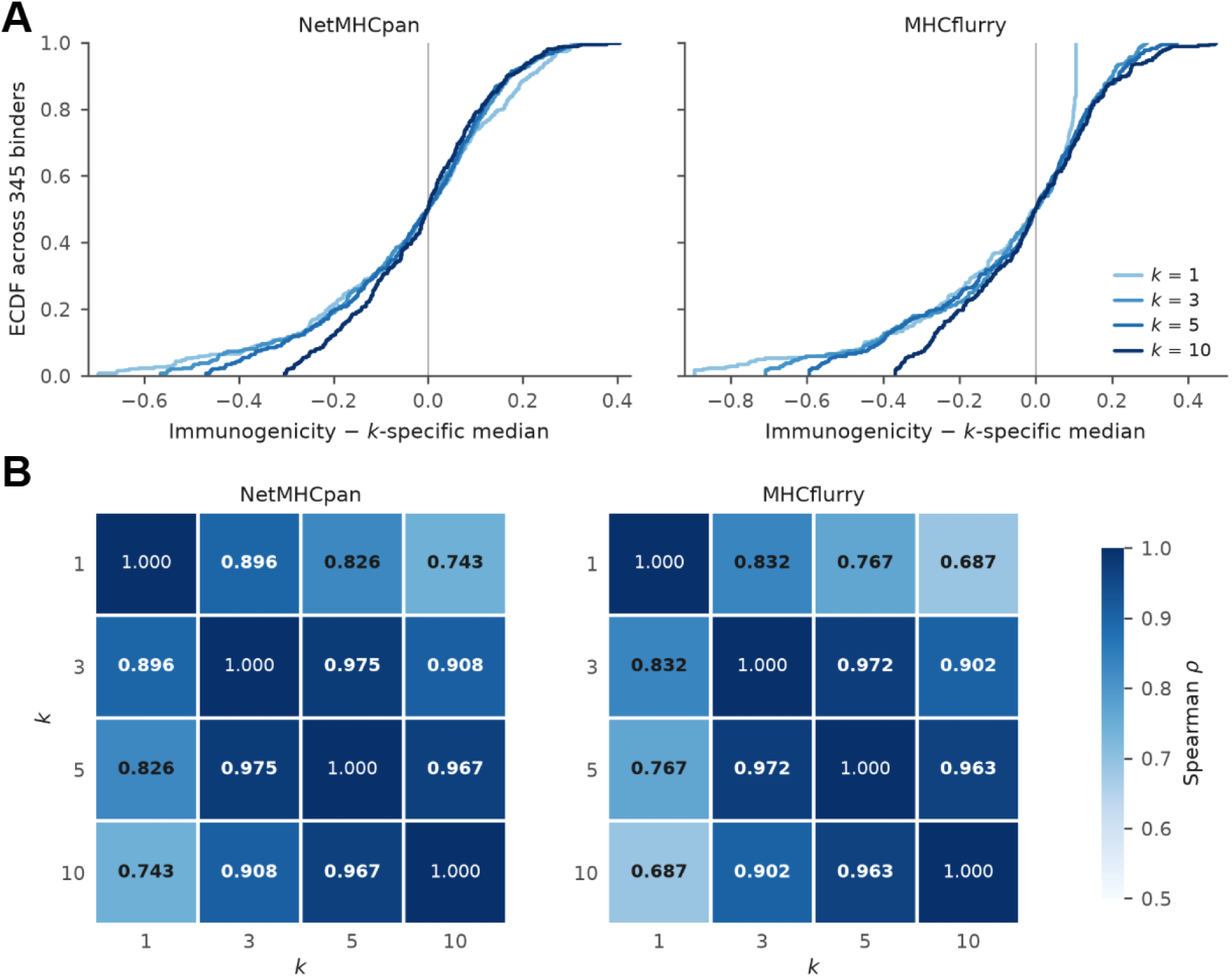
A, ECDF curves of binder immunogenicity scores by aggregating the top 1, 3, 5, and 10 most immunogenic peptides in each binder. Immunogenicity scores for each k are centered by median. B, Agreement in relative rankings of binder immunogenicity scores at different k values.

**Supplementary Figure 3.**
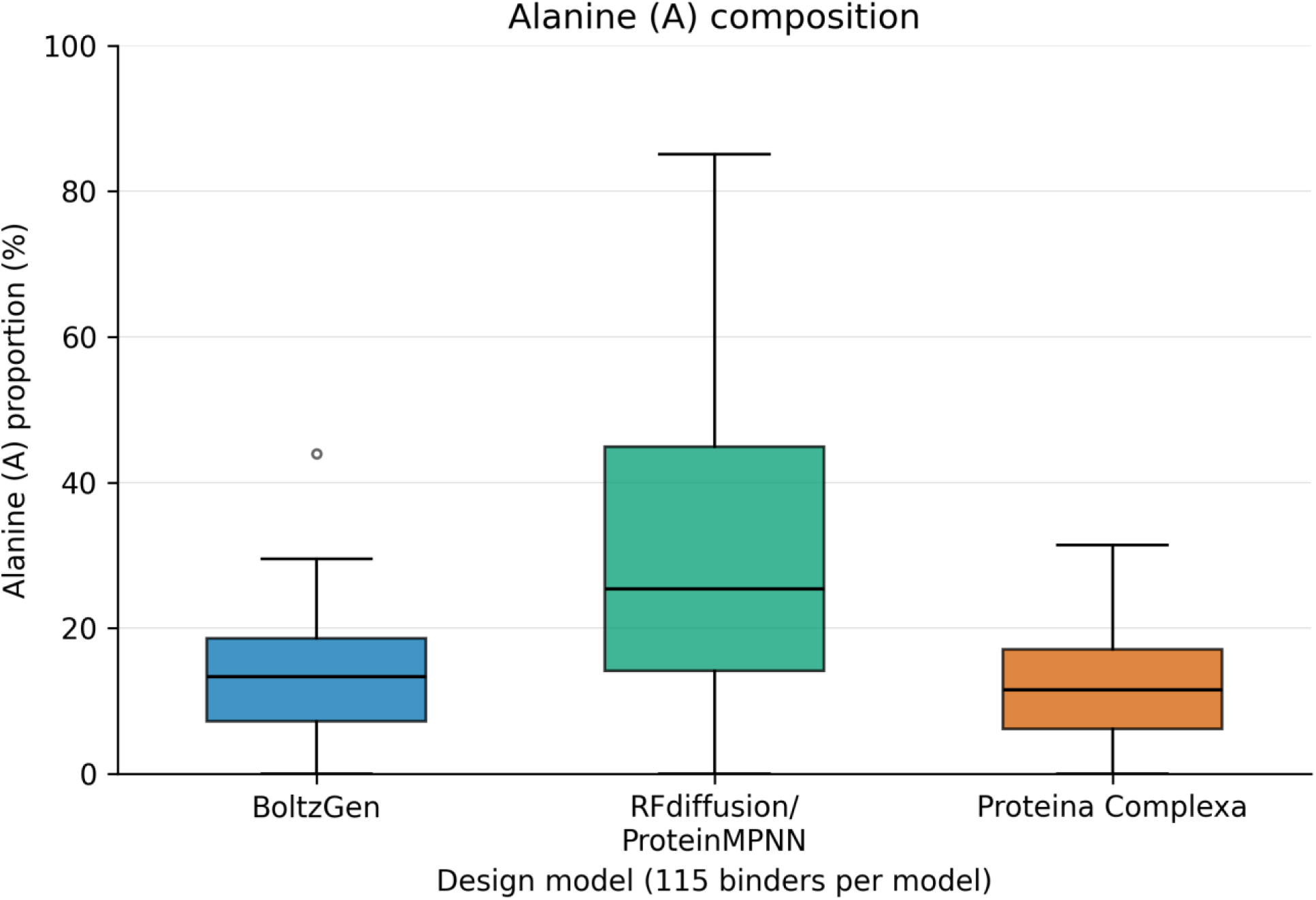
Distribution of alanine (a preferred anchor residue for A*02:01) content in binder sequences among three generative models. In each binder, the number of alanine was counted and divided by binder length to get the alanine content.

## References

1. Yakes, F. M. et al. Herceptin-induced Inhibition of Phosphatidylinositol-3 Kinase and Akt Is Required for Antibody-mediated Effects on p27, Cyclin D1, and Antitumor Action. Cancer Res. 62, 4132–4141 (2002).

2. Kim, K. J. et al. Inhibition of vascular endothelial growth factor-induced angiogenesis suppresses tumour growth in vivo. Nature 362, 841–844 (1993).

3. Bargou, R. et al. Tumor Regression in Cancer Patients by Very Low Doses of a T Cell–Engaging Antibody. Science 321, 974–977 (2008).

4. Gregorou, M. & Rees, A. R. Properties of a monoclonal antibody to epidermal growth factor receptor with implications for the mechanism of action of EGF. EMBO J. 3, 929–937 (1984).

5. Orlova, A. et al. Tumor Imaging Using a Picomolar Affinity HER2 Binding Affibody Molecule. Cancer Res. 66, 4339–4348 (2006).

6. Zundel, D. et al. Development and evaluation of an enzyme-linked immunoassay for the prostate: specific antigen utilizing two monoclonal antibodies. Urol. Res. 18, 327–330 (1990).

7. Slamon, D. J. et al. Use of chemotherapy plus a monoclonal antibody against HER2 for metastatic breast cancer that overexpresses HER2. N. Engl. J. Med. 344, 783–792 (2001).

8. De Masi, F. et al. High throughput production of mouse monoclonal antibodies using antigen microarrays. PROTEOMICS 5, 4070–4081 (2005).

9. Phakham, T. et al. Highly efficient hybridoma generation and screening strategy for anti-PD-1 monoclonal antibody development. Sci. Rep. 12, 17792 (2022).

10. Philpott, D. N. et al. Rapid On-Cell Selection of High-Performance Human Antibodies. ACS Cent. Sci. 8, 102–109 (2022).

11. Schofield, D. J. et al. Application of phage display to high throughput antibody generation and characterization. Genome Biol. 8, R254 (2007).

12. Styles, M. J. et al. PANCS-Binders: a rapid, high-throughput binder discovery platform. Nat. Methods 22, 1720–1730 (2025).

13. Touti, F., Gates, Z. P., Bandyopadhyay, A., Lautrette, G. & Pentelute, B. L. In-solution enrichment identifies peptide inhibitors of protein–protein interactions. Nat. Chem. Biol. 15, 410–418 (2019).

14. Quartararo, A. J. et al. Ultra-large chemical libraries for the discovery of high-affinity peptide binders. Nat. Commun. 11, 3183 (2020).

15. Silva, D.-A. et al. De novo design of potent and selective mimics of IL-2 and IL-15 Nature 565, 186–191 (2019).

16. Cao, L. et al. De novo design of picomolar SARS-CoV-2 miniprotein inhibitors. Science 370, 426–431 (2020).

17. Quijano-Rubio, A. et al. De novo design of modular and tunable protein biosensors. Nature 591, 482–487 (2021).

18. Vázquez Torres, S., et al. De novo design of high-affinity binders of bioactive helical peptides. Nature 626, 435–442 (2024).

19. Chevalier, A. et al. Massively parallel de novo protein design for targeted therapeutics. Nature 550, 74–79 (2017).

20. Sesterhenn, F. et al. De novo protein design enables the precise induction of RSV-neutralizing antibodies. Science 368, eaay5051 (2020).

21. Watson, J. L. et al. De novo design of protein structure and function with RFdiffusion. Nature 620, 1089–1100 (2023).

22. Bennett, N. R. et al. Improving de novo protein binder design with deep learning. Nat. Commun. 14, 2625 (2023).

23. Huang, P.-S., Boyken, S. E. & Baker, D. The coming of age of de novo protein design. Nature 537, 320–327 (2016).

24. Yang, W. et al. The past, present and future of de novo protein design. Nature 652, 1139–1152 (2026).

25. Stark, H. et al. BoltzGen: Toward Universal Binder Design. 2025.11.20.689494 Preprint at 10.1101/2025.11.20.689494 (2026).

26. Didi, K., et al. Scaling Atomistic Protein Binder Design with Generative Pretraining and Test-Time Compute. in International Conference on Learning Representations (2025).

27. Pacesa, M. et al. One-shot design of functional protein binders with BindCraft. Nature 646, 483–492 (2025).

28. King, C. et al. Removing T-cell epitopes with computational protein design. Proc. Natl. Acad. Sci. 111, 8577–8582 (2014).

29. Makuch, M. et al. The TNFα-binding domain of the therapeutic antibody adalimumab elicits CD4 T-cell responses in rheumatoid arthritis patients. Front. Immunol. 16, (2025).

30. Baert, F. et al. Influence of Immunogenicity on the Long-Term Efficacy of Infliximab in Crohn’s Disease. N. Engl. J. Med. 348, 601–608 (2003).

31. Casadevall, N. et al. Pure Red-Cell Aplasia and Antierythropoietin Antibodies in Patients Treated with Recombinant Erythropoietin. N. Engl. J. Med. 346, 469–475 (2002).

32. Bartelds, G. M. et al. Development of Antidrug Antibodies Against Adalimumab and Association With Disease Activity and Treatment Failure During Long-term Follow-up. JAMA 305, 1460–1468 (2011).

33. Carter, P. J. & Quarmby, V. Immunogenicity risk assessment and mitigation for engineered antibody and protein therapeutics. Nat. Rev. Drug Discov. 23, 898–913 (2024).

34. Barykina, N. V. & Verkhusha, V. V. Intracellular protein binders for imaging, control and future therapeutics. *Nat*. Biomed. Eng. 10, 2327–2344 (2026).

35. Wolfsberg, E. et al. Machine-guided dual-objective protein engineering for deimmunization and therapeutic functions. Cell Syst. 16, (2025).

36. Parker, A. S., Zheng, W., Griswold, K. E. & Bailey-Kellogg, C. Optimization algorithms for functional deimmunization of therapeutic proteins. BMC Bioinformatics 11, 180 (2010).

37. Salvat, R. S., Choi, Y., Bishop, A., Bailey-Kellogg, C. & Griswold, K. E. Protein deimmunization via structure-based design enables efficient epitope deletion at high mutational loads. Biotechnol. Bioeng. 112, 1306–1318 (2015).

38. Schubert, B. et al. Population-specific design of de-immunized protein biotherapeutics. PLOS Comput. Biol. 14, e1005983 (2018).

39. De Groot, A. S., Knopp, P. M. & Martin, W. De-immunization of therapeutic proteins by T-cell epitope modification. Dev. Biol. 122, 171–194 (2005).

40. Neefjes, J., Jongsma, M. L. M., Paul, P. & Bakke, O. Towards a systems understanding of MHC class I and MHC class II antigen presentation. Nat. Rev. Immunol. 11, 823–836 (2011).

41. Comber, J. D. & Philip, R. MHC class I antigen presentation and implications for developing a new generation of therapeutic vaccines. Ther. Adv. Vaccines 2, 77–89 (2014).

42. Sarkizova, S. et al. A large peptidome dataset improves HLA class I epitope prediction across most of the human population. Nat. Biotechnol. 38, 199–209 (2020).

43. Gragert, L. et al. Classical HLA allele and haplotype frequency estimates in US populations. Hum. Immunol. 87, 111792 (2026).

44. Gonzalez-Galarza, F. F. et al. Allele frequency net database (AFND) 2020 update: gold-standard data classification, open access genotype data and new query tools. Nucleic Acids Res. 48, D783–D788 (2020).

45. O’Donnell, T. J., Rubinsteyn, A. & Laserson, U. MHCflurry 2.0: Improved Pan-Allele Prediction of MHC Class I-Presented Peptides by Incorporating Antigen Processing. Cell Syst. 11, 42–48.e7 (2020).

46. Nilsson, J. B., Greenbaum, J., Peters, B. & Nielsen, M. NetMHCpan-4.2: improved prediction of CD8+ epitopes by use of transfer learning and structural features. Front. Immunol. 16, 1616113 (2025).

47. Dauparas, J. et al. Robust deep learning–based protein sequence design using ProteinMPNN. Science 378, 49–56 (2022).

48. Gaza, J., Roth, M. J., Montelione, G. T. & Perez, A. Hybrid AI/physics pipeline for miniprotein binder prioritization: application to the BRD3 ET domain. Chem. Commun. 61, 19028–19031 (2025).

49. Kırboğa, K. K. & Küçüksille, E. U. Integration of Evolutionary Analysis With RFdiffusion for De Novo Design of Aggregation-Resistant Frataxin. Proteins Struct. Funct. Bioinforma. 94, 1225–1244 (2026).

50. Goodnow, C. C., Sprent, J., de St Groth, B. F. & Vinuesa, C. G. Cellular and genetic mechanisms of self tolerance and autoimmunity. Nature 435, 590–597 (2005).

51. Olivier, T., Haslam, A., Tuia, J. & Prasad, V. Eligibility for Human Leukocyte Antigen–Based Therapeutics by Race and Ethnicity. *JAMA Netw*. Open 6, e2338612 (2023).

52. Gragert, L., Madbouly, A., Freeman, J. & Maiers, M. Six-locus high resolution HLA haplotype frequencies derived from mixed-resolution DNA typing for the entire US donor registry. Hum. Immunol. 74, 1313–1320 (2013).

53. Abramson, J. et al. Accurate structure prediction of biomolecular interactions with AlphaFold 3. Nature 630, 493–500 (2024).

54. Eisenberg, D., Weiss, R. M. & Terwilliger, T. C. The helical hydrophobic moment: a measure of the amphiphilicity of a helix. Nature 299, 371–374 (1982).

55. Giménez-Andrés, M., Čopič, A. & Antonny, B. The Many Faces of Amphipathic Helices. Biomolecules 8, 45 (2018).

56. Fernández-Vidal, M., Jayasinghe, S., Ladokhin, A. S. & White, S. H. Folding amphipathic helices into membranes: amphiphilicity trumps hydrophobicity. J. Mol. Biol. 370, 459–470 (2007).

57. Zheng, Z. et al. Scaffold-Lab: Critical evaluation and ranking of protein backbone generation methods in a unified framework. PLOS Comput. Biol. 22, e1014290 (2026).

58. Ertelt, M. et al. HyperMPNN – A general strategy to design thermostable proteins learned from hyperthermophiles. 2024.11.26.625397 Preprint at 10.1101/2024.11.26.625397 (2024).

59. Halbwedl, N. & Zacharias, M. AlphaFold2-Guided Cyclic Peptide Stabilizer Design to Target Protein–Protein Interactions. Proteins Struct. Funct. Bioinforma. 94, 1356–1370 (2026).

60. Schymkowitz, J. et al. The FoldX web server: an online force field. Nucleic Acids Res. 33, W382–W388 (2005).

61. Sergeeva, A. P. et al. DIP/Dpr interactions and the evolutionary design of specificity in protein families. Nat. Commun. 11, 2125 (2020).

62. Tao, F., Sun, J., Gao, P., Gao, G. F. & Wu, B. Reliable prediction of protein–protein binding affinity changes upon mutations with Pythia-PPI. Natl. Sci. Rev. 12, nwaf231 (2025).

63. Wu, F. & Li, S. Z. Dynamics-inspired Structure Hallucination for Protein-protein Interaction Modeling. arXiv.org https://arxiv.org/abs/2601.06214v1 (2026).

64. Deng, A., et al. Predicting mutational effects on protein binding from folding energy. Preprint at 10.48550/arXiv.2507.05502 (2025).

65. Mo, Y., Hong, X., Gao, B., Jia, Y. & Lan, Y. Multi-level Interaction Modeling for Protein Mutational Effect Prediction. Preprint at 10.48550/arXiv.2405.17802 (2024).

66. Sapozhnikov, Y., Patel, J. S., Ytreberg, F. M. & Miller, C. R. Statistical modeling to quantify the uncertainty of FoldX-predicted protein folding and binding stability. BMC Bioinformatics 24, 426 (2023).

67. Zhang, J. & Xiong, Y. PackPPI: An integrated framework for protein–protein complex side-chain packing and ΔΔG prediction based on diffusion model. Protein Sci. Publ. Protein Soc. 34, e70110 (2025).

68. Huehls, A. M., Coupet, T. A. & Sentman, C. L. Bispecific T cell engagers for cancer immunotherapy. Immunol. Cell Biol. 93, 290–296 (2015).

69. Moise, L. et al. The two-faced T cell epitope: Examining the host-microbe interface with JanusMatrix. Hum. Vaccines Immunother. 9, 1577–1586 (2013).

70. Salvat, R. S. et al. Computationally driven deletion of broadly distributed T cell epitopes in a biotherapeutic candidate. Cell. Mol. Life Sci. 71, 4869–4880 (2014).

71. Saha, A., McCarthy, M. I., Fischer, S. K., Sperinde, G. & Hammer, C. HLA Class II Alleles Are Associated With Anti-Drug Antibodies in Ulcerative Colitis Patients Treated With Etrolizumab. HLA 107, e70557 (2026).

72. Soto, C. et al. High Frequency of Shared Clonotypes in Human T Cell Receptor Repertoires. Cell Rep. 32, (2020).

73. Emerson, R. O. et al. Immunosequencing identifies signatures of cytomegalovirus exposure history and HLA-mediated effects on the T cell repertoire. Nat. Genet. 49, 659–665 (2017).

74. Tadros, D. M., Eggenschwiler, S., Racle, J. & Gfeller, D. The MHC Motif Atlas: a database of MHC binding specificities and ligands. Nucleic Acids Res. 51, D428–D437 (2023).

75. Xia, H., et al. Computational prediction of MHC anchor locations guides neoantigen identification and prioritization. Sci. Immunol. 8, eabg2200 (2023).

